# Infection sequence, but not host diet, determines the outcome of natural-enemy interactions between a granulovirus and a parasitoid in *Plodia interpunctella*

**DOI:** 10.64898/2026.12.23.776494

**Authors:** Lily Buenting, Susana Cadavid-Palacio, Senay Yitbarek

## Abstract

The order of parasite infections may influence the outcome of coinfection, but how host nutrition shapes these interactions remains unclear. We examined how the order of parasite infection and host diet mediated the interaction between the granulovirus of the stored-produced moth *Plodia interpunctella* (PiGV) and its koinobiont endoparasitoid, the parasite wasp *Venturia canescens,* both natural enemies of *P. interpunctella*. Moth larvae of *P. interpunctella* fed high-and low-quality diets were exposed to PiGV, *V. canescens*, to both about 5 days apart in either sequence, or to neither. Either parasite was more successful when it infected its host first, although their first-arrival advantages did not differ statistically. Arriving second, however, cost the two parasites unequally. PiGV maintained approximately one-fifth of its single-exposure infection success under both diets, while *V. canescens* maintained approximately one half. The low diet reduced the emergence of adults from 81 to 28% and that of parasitoids from 82 to 41%, yet PiGV related death rates changed relatively little (81% low-quality diet and 84% high-quality diet) and there was no significant effect of diet on the infection-order outcome. Although PiGV infected older larvae when *V. canescens* infected first, increased resistance with age might also have played a role. Host nutrition limited the development of both the moth and the parasitoid but not the outcome of coinfection, which depended on the order of infection.

**OPEN RESEARCH STATEMENT:** The code used in this study is openly available in Zenodo. https://doi.org/10.5281/zenodo.25543560

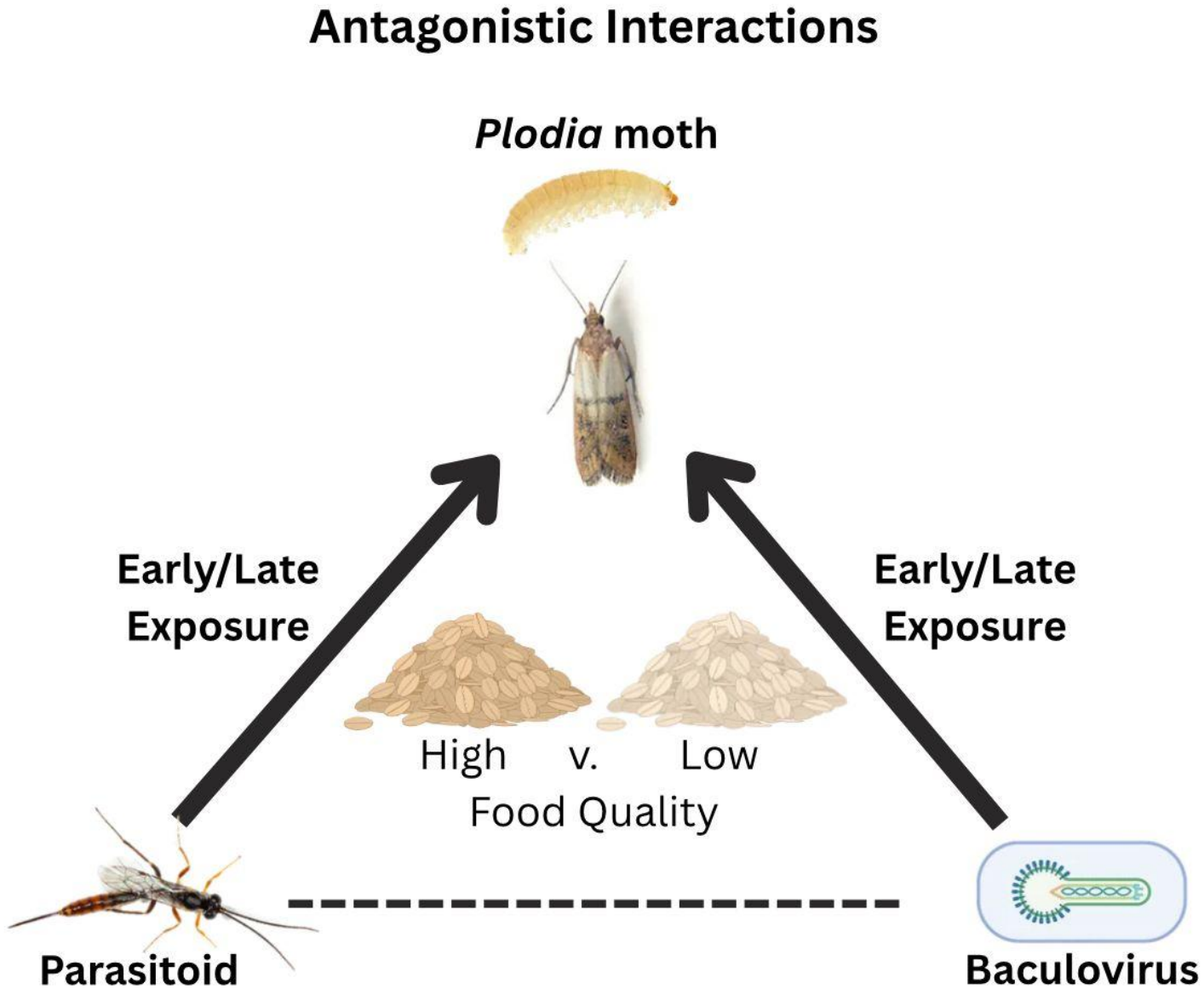

## 1. Introduction

Parasites are pervasive throughout the natural world, with some studies estimating that they comprise at least 30% of all named species. Parasites contribute significantly to the maintenance of biodiversity including the regulation of host populations, structuring foodwebs, and altering ecosystem services. Coinfecting parasites frequently infect hosts and can impact host population dynamics, parasite virulence, and host immune responses. Within hosts, coinfecting parasites can interact directly through interference competition by inhibiting each other’s growth, indirectly through exploitative competition for shared host resources, and immune-mediated interactions including apparent competition or facilitation. Interacting parasites can reshape epidemiological dynamics and outcomes of infections with consequences for host fitness.

The order and timing of coinfections can influence infection outcomes (Hoverman et al. 2013; Karvonen et al. 2019). Although most research has focused on simultaneous coinfections, sequential coinfections are likely more common in nature (Karvonen et al. 2019; Marchetto and Power 2018). In a sequential coinfection, one parasite establishes in the host before a second parasite arrives later. Studies of sequential coinfections have often found negative consequences for the second-arriving parasite. In white campion (Silene latifolia), early-arriving strains of the anther-smut fungus Microbotryum had a competitive advantage that excluded later-arriving strains (Hood 2003). In barley, sequential coinfection by two viruses changed within-host virus concentrations, with the later-arriving virus generally reaching lower concentrations (Marchetto and Power 2018). In honey bees, whichever Nosema species arrived first suppressed the later-arriving species, but this suppression was asymmetric, whereas simultaneous coinfection showed no such differences (Natsopoulou et al. 2015). In larval amphibians, simultaneous coinfection with two trematodes showed no interaction, but sequential coinfection produced asymmetric competition, suggesting that infection sequence can structure parasite communities within hosts in nature (Hoverman et al. 2013). However, the strength and direction of these effects depend on environmental context, including host food availability (Zilio and Koella 2020) and host immune signalling (Halliday et al. 2018).

Multiple parasites infecting a host can interact antagonistically or synergistically by competing for shared host resources (Pedersen and Fenton 2007, Griffiths et al. 2014). Resource-mediated interactions serve as a potential mechanism for priority effects. The first arriving parasites depleting host resources places later arriving parasites at a disadvantage (Jackson et al. 2006, Mideo 2009, Lange et al. 2014). Whether resource competition drives priority effects among coinfecting parasites is moderated by host diet quality. In coinfected daphnia hosts, prior residency by a bacterial pathogen resulted in an advantage over a microsporidian when hosts were fed with a high quality phosphorus diet but priority effects were not found in low diets indicating reduced resource competition (Sedlacek et al. 2025). When resource competition does not drive priority effects other mechanisms may shape parasite interactions (Lohr et al. 2010; Ben-Ami et al. 2011; Hoverman et al. 2013).

In this study, we investigated the effects of resources available to the host and stage-mediated priority effects in a host-virus-parasitoid system involving the The Indian meal moth (*Plodia interpunctella*) and two of its natural enemies: the granulovirus PiGV and the parasitoid wasp *Venturia canescens.* In the Plodia system, resistance to PiGV has been shown to come at the cost of prolonged host development, but the degree of resistance and its associated costs depends on resource quality, historical contingency, and timescale of selection (Boots and Begon 1993, Boots 2011, Bartlett et al. 2018, 2020, Visher et al. 2022). Reducing diet quality decreased *V. canescens* emergence from Plodia hosts especially at early host instars, as the wasps’s development depends on host growth after parasitism (Harvey et al. 1994, Harvey et al 1995). Stage-mediated priority effects influence the window of host susceptibility to each natural enemy. PiGV is most effective in early instars, while fifth instars are resistant to infection (Sait et al. 1994, Boots and Begon 1993). V. canescens develops optimally in the third and fourth-instarts and continues to grow after host parasitism (Harvey et al. 1994, 1995). Prior virus infection of larvae resulted in reduced *V.canescans* egg production (Sait et al. 1996). The sequence in which PiGV and *V. canescens* were introduced into Plodia populations impacted host and parasitoid dynamics (Sait et al 2000). However, it remains unclear how stage-mediated priority effects are mediated by the resources available to the host.

We examined whether PiGV and *V. Canescens* interactions depended on both the order of natural-enemy encounters with their host and the resource environment experienced by the interaction. We manipulated the arrival order of natural enemies and host resource quality, and followed the host through development to quantify the emergence of adults, parasitoids, and PiGV infections or mortality in the host. We predicted that the establishment of the first natural enemy would compromise the potential success of the second one, and thus create priority effects on the outcome of their interaction. In addition, we predicted that the effects of arrival order would be modified by host resource quality, affecting the condition and the development time of the host. We hypothesized that establishment by the first natural enemy in the host would have a priority effect on the interaction between the two natural enemies, thereby affecting the outcome of this interaction. Additionally, we expected that the quality of the resource the host is feeding on would influence the interaction between the two natural enemies, potentially through its effects on the development and survival of the host. Thus, we tested if multiple natural enemy interaction outcomes depend on the order of natural enemy arrival and the environmental context in which they interact.

## 2. Materials and Methods

### 2.1. Host-parasite system

We examined the priority effects of two natural enemies of the Indian meal moth, *Plodia interpunctella*, *Plodia interpunctella* granulovirus (*Pi*GV) and the parasitoid wasp *Venturia canescens*. *P. interpunctella* is a stored-product pest that feeds on grains and other cereal-based food resources, with its larvae feeding and developing inside these resources. A large outbred population of *P. interpunctella* has been maintained in the laboratory for many generations. This population was established through outcrossing of existing laboratory strains with populations obtained from USDA repositories to maintain standing genetic variation in traits affecting life history and resistance to pathogens. *Pi*GV is a naturally occurring baculovirus transmitted orally when susceptible larvae consume viral occlusion bodies in the environment. Infection occurs in midgut of larvae and then spreads to other tissues, with lethal infections resulting in host mortality prior to pupation and preventing development into an adult moth (Begon et al., 1993; Laughton et al., 2017). *V. canescens* is a koinobiont endoparasitoid that oviposits in *P. interpunctella* larvae, developing in the larvae while it continues to feed and grow, and emerges as a parasitoid. The viral stock used in these experiments was derived from a viral isolate, while the parasitoid culture was originally obtained from the Burke laboratory at the University of Georgia, where it is maintained by continuously rearing wasps on *P. interpunctella* larvae at 27°C, 40-62% relative humidity, and a 12:12 light:dark photoperiod; emerging adult wasps are held in mesh cages and fed honey and water in 0.5% agar. Thus, although both natural enemies exploit the same individual host, they do so in a different manner, and the interaction between them may be affected by the order in which they encounter the host.

### 2.2. Culture conditions

Prior to the focal experiment, *P. interpunctella* larvae from the laboratory stock population were reared through approximately one to three generations of larval development and adult moth emergence to generate the host cohorts used in the experiment. Adults were allowed to reproduce, and larvae from the resulting offspring were used to establish experimental treatments. Rearing larvae through the larger laboratory stock population rather than isolated family lines helped retain the genetic diversity present in the outbred colony (Leftwich et al. 2021). Host preparation differed for the low-quality food treatment. To establish larvae for these treatments, moths were reared for one complete generation under low-quality food conditions, progressing from larvae to adults and then producing the offspring larvae used in the focal experiment. Consequently, larvae assigned to the low-quality experimental treatments were produced by adults that had themselves developed under the low-quality food treatment. Untreated control boxes within each food-quality treatment were generated from the same respective host cohorts.

To determine whether the host nutritional environment modified priority effects, larvae were reared under either high- or low-quality food conditions following the methods by Boots 2011. The standard high-quality *P. interpunctella* laboratory diet consisted of 500 g cereal mix, 100 g brewer’s yeast, 2.2 g methyl paraben, 2.2 g sorbic acid, 125 mL honey, and 125 mL glycerol. The high-quality treatment used this standard diet without modification. For the low-quality treatment, the cereal component was reduced to 170 g cereal mix and supplemented with 330 g methylcellulose, while all other components remained unchanged (100 g brewer’s yeast, 2.2 g methyl paraben, 2.2 g sorbic acid, 125 mL honey, and 125 mL glycerol). Approximately 66% of the cereal component was replaced with methylcellulose, resulting in a lower quality diet, but the total mass of cereal-plus-methylcellulose substrate remained constant (Boots & Begon. 1994). Larvae were kept on their assigned food-quality treatment for the duration of the experiment. The amount of substrate in each experimental box was 40 g. Relative humidity was 50% (±10 percentage points) in all boxes.

Food quality affected host developmental rate, with larvae maintained on low-quality food developing approximately two days more slowly than larvae maintained on high-quality food. Therefore, there were delays in the exposures to natural-enemies for hosts in the low-quality treatments were delayed relative to the hosts in the high-quality treatments. To ensure that larvae on both food-quality treatments would encounter PiGV and *V. canescence* at similar stages of development, the timing of exposures was adjusted to compensate for differences in host developmental time.

### 2.3. Experimental Design

The experiment crossed enemy-exposure treatment with host food quality. Larvae were assigned to one of five exposure treatments: (1) untreated control, in which larvae received neither natural enemy; (2) virus only, in which larvae were exposed to PiGV alone; (3) parasitoid only, in which larvae were exposed to *V. canescens* alone; (4) virus first, in which larvae were exposed to PiGV followed by *V. canescens*; and (5) parasitoid first, in which larvae were exposed to *V. canescens* followed by PiGV. Each exposure treatment was conducted under both high- and low-quality food conditions.

Initial experimental exposures began at approximately day 15 of larval development under high-quality food conditions and approximately day 17 under low-quality food conditions to account for slower host development. PiGV was introduced during the third larval instar in the virus-only and virus-first treatments, whereas *V. canescens* was introduced once larvae had reached approximately their fourth instar. Consequently, larvae in the parasitoid-first treatment received PiGV at a later developmental stage than those in the virus-only and virus-first treatments.

For the sequential-exposure treatments, each host cohort was exposed to each of the natural enemies. Each sequential exposure was intended to be separated by approximately five days, but this was modified depending on the development of the host. This interval was selected to allow for the first natural enemy to become established in the host before introducing the second enemy. Because PiGV infection spreads from the midgut into secondary tissues and *V. canescens* develops inside its larval host, the separation of exposures allowed the initial infection/parasitoid development to commence (Begon et al., 1993; Harvey & Thompson, 1995). There were three replicate boxes per treatment × food-quality combination and each box contained 30 larvae. Hence, there were a total of 30 experimental boxes and 900 larvae at the start of the experiment.

High- and low-quality food treatments were established in separate experimental runs using the same laboratory host population and corresponding natural-enemy exposure treatments.

### 2.4. PiGV Exposure

Larvae assigned to virus-containing treatments were exposed to a 10^−1^ dilution of PiGV, corresponding approximately to the median lethal dose (*LD _50_*) for third-instar *P. interpunctella* larvae. Larvae received viral exposure in their third-instar in virus-only and virus-first treatments, whereas larvae in the parasitoid-first treatment received PiGV at a later developmental stage. The amount of virus used was identical for all treatments. To ensure larvae fed during the viral exposure, they were transferred off food and starved to increase feeding motivation. Larvae maintained on high-quality food were starved for approximately 2 h, whereas larvae maintained on low-quality food were starved for approximately 1.5 h to account for their reduced nutritional condition.

Following starvation, we exposed P. interpunctella larvae to PiGV using a droplet-feeding method adapted from Boots and Mealor (2007) and McTaggart et al. (2015). Larvae were transferred to Petri dishes containing droplets of a 10-1 dilution of the PiGV stock in a sucrose solution containing 1% of Coomassie Brilliant Blue R-250. Larvae were allowed to feed for 15 to 30 min, as we used visible blue coloration in the gut to confirm ingestion before returning larvae to their assigned food treatments. The direct droplet feeding exposure was used to maximize the likelihood of viral ingestion and infection, allowing us to assess variation in final host fate following viral exposure.

### 2.5. Parasitoid Exposure

Larvae were exposed to adult *V. canescens* once they had reached at least the early fourth-instar stage, when larvae were developmentally suitable for parasitism (Harvey & Thompson, 1995; Sait et al., 1995). Two adult parasitoids were introduced into each parasitoid-containing experimental treatment box. In the virus-first treatments, larvae were removed from the food substrate and subsequently placed on its surface to facilitate access by the introduced parasitoids. Adult parasitoids remained in the parasitoid-only and virus-first treatment boxes until death, whereas the initially introduced parasitoids in the parasitoid-first treatments were removed prior to subsequent PiGV administration.

Parasitoids were introduced when larvae were approximately fourth larval instar in the parasitoid-only and parasitoid-first treatments. PiGV was then introduced in the parasitoid-first treatment after an interval to enable parasitoids to become established. In the virus-first treatment, larvae were exposed to PiGV whey they were third instar and parasitoids were introduced when the larvae when the larvae were fourth instar. In low-quality treatments, all exposures were delayed to accommodate slower development of the host. Accordingly, the two sequential-exposure treatments received the same two natural enemies, but differed in their sequence of arrival and with host age at the time of viral exposure.

### 2.6. Monitoring and host-fate determination

Experimental boxes were monitored approximately every two to four days throughout larval and pupal development stages and until adults emerged. Experiments generally lasted about four weeks following initial natural-enemy exposure. Information was recorded for the developmental progression of larvae/pupae, characteristic PiGV-associated mortality, mortality without visible signs of PiGV infection, emergence of adult moths, and emergence of adult parasitoids. PiGV-associated mortality was identified through visual inspection of larvae exhibiting colors indicative of viral infection, including pinkish-white or opaque white coloration. Larvae that died without exhibiting these characteristic symptoms were recorded separately.

For the purposes of analysis, Final host fate was therefore one of four outcomes: emergence of an adult moth, emergence of adult parasitoid, mortality due to PiGV or other mortality (i.e. before emergence as an adult). Both of the latter two mortalities refer to larvae failing to emerge as adult moths. Adult moths and parasitoids were recorded as successfully emerged individuals irrespective of whether they were subsequently found to be alive or dead.

To distinguish newly emerged parasitoid offspring from the adult parasitoids initially introduced into the experimental treatments, the two original parasitoids were excluded from final emergence counts. In parasitoid-only and virus-first treatments, this was accomplished by accounting for the two initially introduced parasitoids when calculating total emergence. In parasitoid-first treatments, the original parasitoids had been removed prior to viral exposure and therefore were not subtracted from final emergence counts.

Final host fate was assigned following completion of the emergence period to reduce the likelihood that slowly developing individuals would be prematurely classified as mortality. Each host contributed to a single recorded final host-fate category, including hosts subjected to sequential exposure to both natural enemies. Developmental progression was also followed longitudinally to describe differences in the timing of outcomes between food-quality treatments.

### 2.7. Statistical Analysis

Statistical analyses were performed in R version 4.5.1 (R Core Team, 2025). To determine the effects of natural-enemy exposure treatment, host food quality, and their interaction on PiGV infection, *V. canescens* success, and adult emergence, quasi-binomial generalized linear models (GLMs) with a logit link were fitted separately to each response, using experimental boxes as independent replicates (n = 3 per treatment and food-quality combination), with success calculated relative to the total number of host fate outcomes within each box. Where applicable, interaction effects were evaluated using F-tests. Using the emmeans package(Lenth & Piaskowski, 2026) pairwise differences were obtained from the model fits using estimated marginal means, with odds ratios (OR), 95% confidence intervals (CI), and Tukey-adjusted p-values reported for all-pairwise comparisons. Planned contrasts were evaluated without adjustment.

Following Delory et al. (2026), reciprocal priority effects were quantified by examining the success of each natural enemy when it arrived in the box first and when it arrived second. The effect of food quality on first-arrival advantages was assessed from the arrival order × food quality interaction in the GLMs. The asymmetry in priority effects was then assessed from ratios of odds ratios (ROR) derived from a binomial generalized estimating equation (GEE) model with a logit link, an exchangeable correlation structure, and box-level clustering to account for the dependence between enemy responses.

To separate out first-arrival advantages from the effects of sequential exposure, the success of each enemy when introduced first or second was compared against its equivalent treatment as a single-enemy treatment. A series of quasi-binomial GLMs were fitted for these comparisons, including enemy identity, exposure status, food quality, and their interactions. Planned interaction contrasts were used to test whether the effects of being exposed sequentially were dependent on natural enemies and/or food-quality conditions. To complement model-based comparisons, response ratios (RR) and log response ratios (lnRR) were calculated from mean box-level success proportions, adapting the log response ratio metric described by Delory et al. (2026, Eq. 3a) to single-enemy reference treatments. Approximate 95% CIs were calculated using the delta method, and bias-corrected lnRRs were additionally estimated following Lajeunesse (2015). The dispersion and deviance residuals were inspected to check model assumptions. Statistical significance was assessed at α = 0.05.

## 3. Results

### 3.1. Asymmetric effects of arriving second

Both natural enemies were less successful when they were introduced after the other, but PiGV experienced a greater proportional reduction relative to its single-enemy treatment. Under high-quality food, PiGV retained only 19.6% of its infection success when arriving second (RR = 0.196), compared with 52.4% for *V. canescens* (RR = 0.524). A similar pattern occurred under low-quality food, where PiGV kept 20.5% (RR = 0.205) and the parasitoid kept 50.8% (RR = 0.508) of their respective single-enemy success (Table S3. Figure 2).

**Figure 1.**
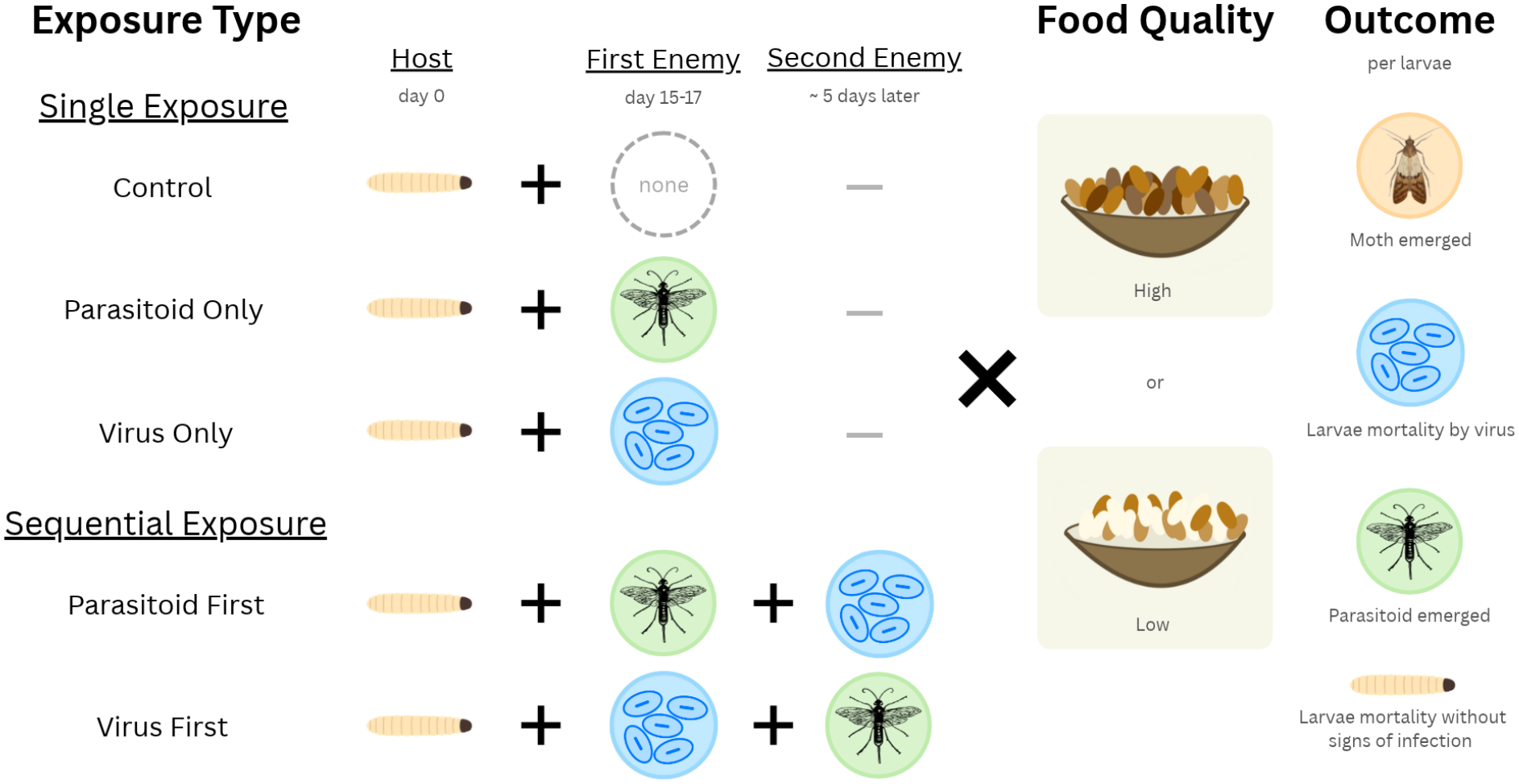
Experimental design used to test effects of natural-enemy arrival order and host resource quality. *Plodia interpunctella* larvae were assigned to untreated control, virus-only, parasitoid-only, virus-first, or parasitoid-first exposure treatments under high- and low-quality food conditions. PiGV was initially introduced during the third larval instar, whereas *V. canescens* was introduced at approximately the fourth instar. The time interval between exposures was approximately 5 days. Under low-quality food conditions exposure timing was delayed to account for slower host development. Final host fate was categorized as adult moth emergence, adult parasitoid emergence, PiGV-associated mortality, or mortality prior to adult emergence without characteristic signs of PiGV infection.

**Figure 2.**
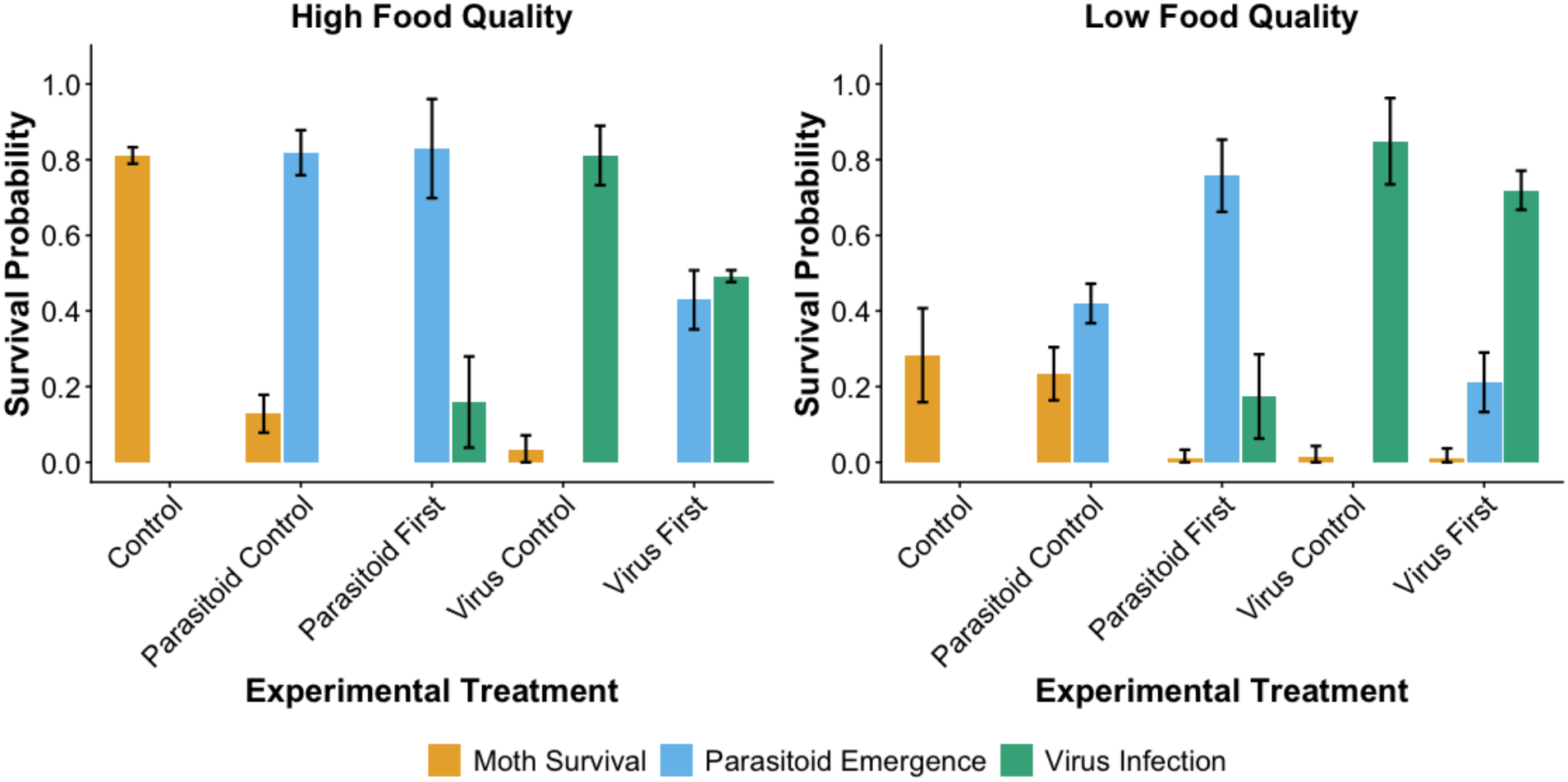
Effects of natural-enemy exposure treatment and food quality on final host fate. Survival probabilities of adult moth emergence, *Venturia canescens* emergence, and PiGV infection in *Plodia interpunctella* across experimental treatments under high- and low-quality food conditions. Bars represent the mean proportion of each outcome across three independent experimental boxes per treatment and food-quality combination, calculated relative to the total number of recorded larval outcomes within each box. Error bars indicate approximate 95% confidence intervals (CIs), calculated as the mean ± 1.96 standard errors (SE). Panels show high-quality (left) and low-quality (right) food conditions.

The quasi-binomial GLM detected asymmetric second-arrival effects under both high-quality (ROR = 0.273, 95% CI: 0.083-0.893, p = 0.034) and low-quality food conditions (ROR = 0.103, 95% CI: 0.028 - 0.375, p = 0.002, Table S5). The strength of this asymmetry did not differ significantly between diets (ROR=0.377, 95% CI:0.065 - 2.179, p = 0.256). This suggests that exposure to the parasitoid before PiGV has a greater negative association with viral success than exposure to PiGV before the parasitoid has with parasitoid success. The two asymmetries counteracted each other. PiGV had both a higher inhibition upon second arrival and a higher reduction upon parasitoid arrival, therefore its first-arrival advantage was similar to that of *V. canescens*. Since the second exposures were five days later in host development than those of the single arrival treatments, the second-arrival effect may stem from these differences in host stage.

### 3.2. Asymmetric effects of subsequent natural-enemy exposure and reciprocal first-arrival advantages

In addition to the asymmetric effect of arriving second, comparisons with single-enemy treatments revealed that PiGV and *V. canescens* responded differently when a second enemy was introduced afterward. Under high-quality food, PiGV infection was approximately 39% lower than in the virus-only treatment (RR = 0.607), whereas parasitoid success remained nearly unchanged (RR = 1.013, Table S3). Under low-quality food, PiGV infection was approximately 15% lower (RR = 0.847), while parasitoid success was about 82% higher (RR = 1.822, Table S3) Figure 2. The quasi-binomial GLM supported these unequal responses under both high-quality (ROR = 0.220, 95% CI: 0.075 - 0.648, p = 0.009) and low-quality food conditions (ROR = 0.106, 95% CI: 0.035 - 0.326, p < 0.001, Table S4). However, the magnitude of asymmetry did not differ significantly between food environments (ROR= 0.484, 95% CI: 0.102 - 2.296, p = 0.338).

Under high quality food, the success of *V. canescens* remained unchanged by exposure to PiGV when the parasitoid was introduced second, whereas viral infection success declined when the virus was introduced second. Under low quality food, in contrast, parasitoid success increased by 82% when PiGV infection was introduced second compared to when parasitoids were introduced without virus (75.8% vs. 41.6%; RR = 1.822; OR = 4.72; 95% CI: 2.313 - 9.417, p < 0.001:, Table S4). Low-quality food treatment by itself reduced parasitoid success by approximately half (81.8% to 41.6%) but second-order exposure to PiGV restored success to 75.8%. While this is the pattern expected if subsequent viral exposure enhanced parasitoid development in nutritionally constrained hosts, we do not know the underlying cause, and the asymmetric responses by the two natural enemies can not in themselves indicate direct facilitation or interference between them.

Despite these asymmetric responses relative to the single treatment, both PiGV and *V. canescens* performed better when they invaded the host first, consistent with reciprocal priority effects. Under high-quality food conditions, the odds of viral infection were 4.99 times higher when PiGV arrived first rather than second (95% CI: 2.08 - 11.95, p <0.001). Similarly, the odds of parasitoid success were 6.20 times higher when *V. canescens* arrived first (95% CI: 2.83 - 13.58, p <0.001, Table S1). These first-arrival advantages were larger under low-quality food, with odds ratios of 13.11 for PiGV (95% CI: 5.05 - 34.00, p<0.001) and 12.71 for *V. canescens* (95% CI: 5.43 - 29.73, p<0.001).

Although the parasitoid showed a slightly greater first-arrival advantage under high-quality food, the difference between natural enemies was not statistically significant (ROR = 0.805, 95% CI: 0.625 - 1.037, p = 0.093). Under low-quality food, both enemies showed nearly identical advantages (ROR = 1.032, 95% CI: 0.741 - 1.438, p = 0.853, Table S2). The difference in asymmetry between food conditions was also not significant (ROR = 1.282, 95% CI: 0.845 - 1.946, p = 0.243).

Additionally, PiGV experienced both a greater reduction in success upon second arrival and a greater relative disadvantage upon subsequent parasitoid arrival; therefore, its first-arrival advantage was similar to that of V. canescens. However, because 92.6-98.9% of hosts in sequential treatments ended in either virus-killed or parasitoid-emerged outcomes, the two outcomes were largely complementary. Comparing the first-arrival odds ratios alone therefore does not fully capture the asymmetry revealed by comparing the sequential outcome of each natural enemy with the outcome in its single-enemy treatment.

### 3.3. Effects of host food quality

Food quality affected moth emergence and parasitoid success more strongly than recorded PiGV infection in the single-exposure treatments. In untreated controls, adult moth emergence was considerably higher under high-quality food (81.2%) than under low-quality food (27.6%; OR = 11.14, 95% CI: 4.30 - 28.86, p = 0.002). Parasitoid success followed a similar pattern, decreasing from 82.1% under high-quality food to 41.4% under low-quality food (OR = 6.39, 95% CI: 3.46 - 11.79, p = 0.001). In contrast, recorded PiGV infection remained similar between high-quality (81.1%) and low-quality food conditions (83.9%; OR = 0.83, 95% CI: 0.22 - 3.17, p = 0.713, Table S6a,), Figure 3 and 4. Therefore, food quality affected emergence of moths and development of parasitoids in these experiments with single exposures.

**Figure 3.**
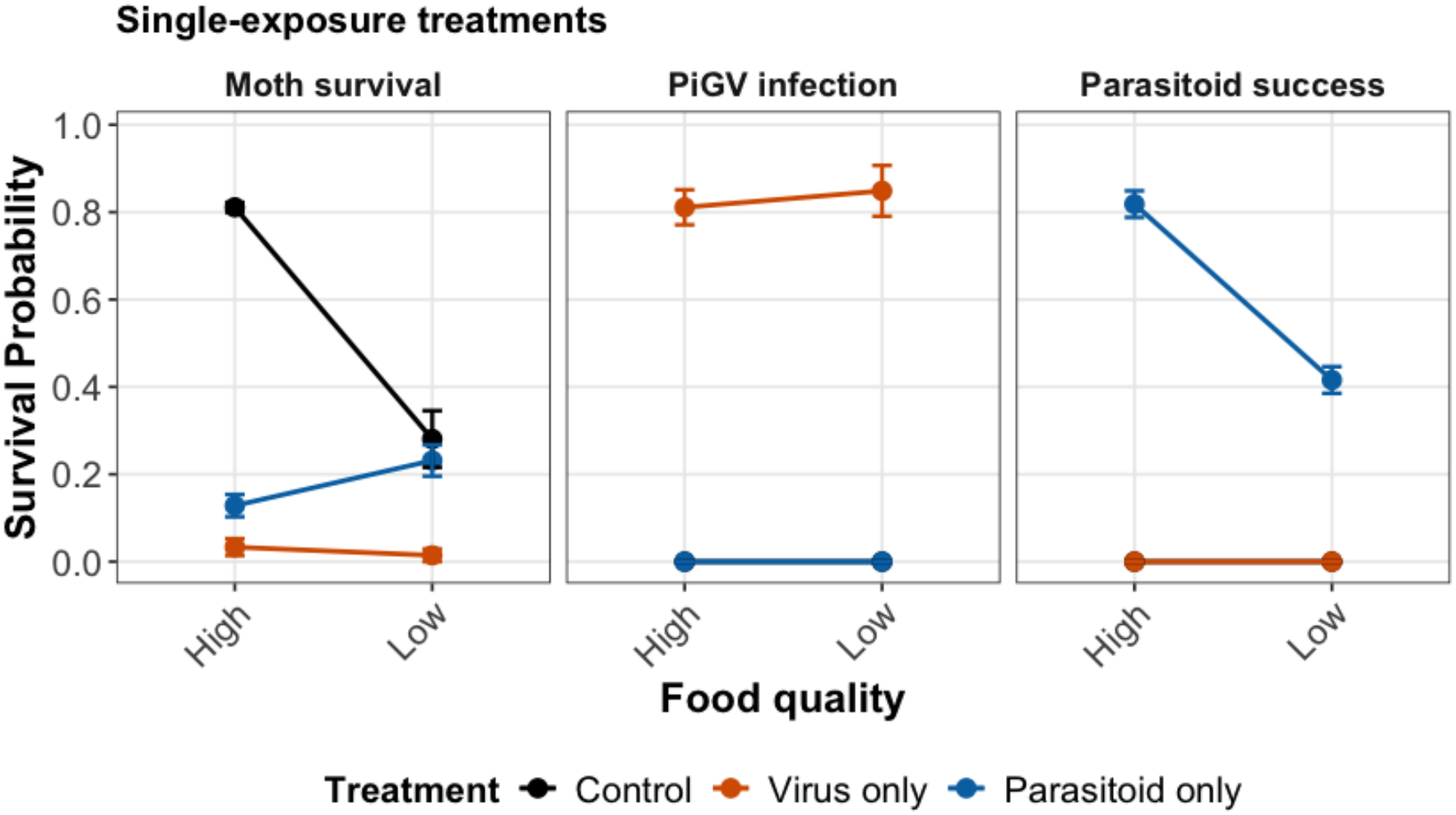
Effects of food quality on outcomes in single-exposure treatments. Mean probabilities of adult moth emergence (host survival), PiGV infection, and *Venturia canescens* emergence across high- and low-quality food conditions in control, virus-only, and parasitoid-only treatments. Points represent the mean proportion of each outcome across three independent experimental boxes (n = 3 per treatment and food-quality combination), calculated relative to the total number of recorded larval outcomes within each box. Error bars indicate ±1 standard error (SE), calculated across experimental boxes. Lines connect treatment means between food-quality conditions to illustrate changes in outcome probabilities.

**Figure 4.**
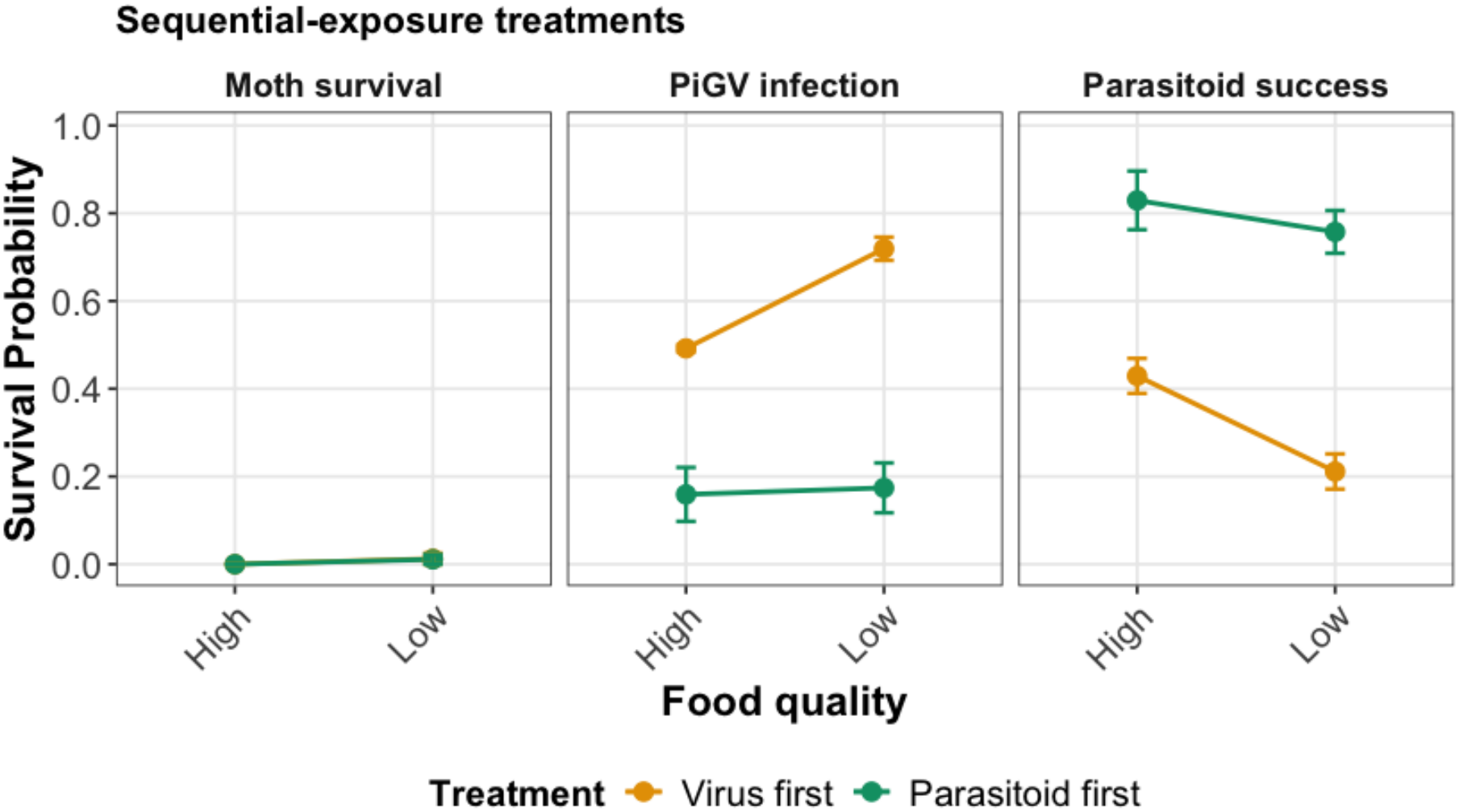
Effects of enemy arrival order and food quality on sequential-exposure outcomes. Mean probabilities of adult moth emergence (host survival), PiGV infection, and *Venturia canescens* emergence under high- and low-quality food conditions when PiGV was introduced before the parasitoid (virus first) or the parasitoid was introduced before PiGV (parasitoid first). Points represent the mean proportion of each outcome across three independent experimental boxes (n = 3 per treatment and food-quality combination), calculated relative to the total number of recorded larval outcomes within each box. Error bars indicate ±1 standard error (SE), calculated across experimental boxes. Lines connect treatment means between food-quality conditions to illustrate differences associated with exposure order and host nutritional conditions.

The quasi-binomial GLM also detected a significant treatment × food-quality interaction for parasitoid success (F₂,₁₂ = 4.42, p = 0.037), but not for PiGV infection (F₂,₁₂ = 1.59, p = 0.248). However, the interaction between exposure order and food quality was not significant for either parasitoid success (F₁,₈ = 1.45, p = 0.264) or PiGV infection (F₁,₈ = 2.82, p = 0.133, Table S6b). Thus, although food quality affected several outcomes for hosts and their natural enemies, it had no significant effect on the first arrival advantages, or asymmetries, of natural enemies.

## 4. Discussion

Our results demonstrate that final host fate following exposure to PiGV and *V. canescens* depended on natural-enemy arrival order, providing evidence consistent with priority effects in this system. Both natural enemies experienced greater success when introduced first rather than second, although comparisons with single-enemy treatments revealed asymmetric changes in their success following sequential exposure. This pattern contrasted with our original expectation that parasitoid exposure followed by viral infection would instead facilitate viral success. Food quality also affected the successful development and emergence of both moth and parasitoid offspring, with parasitoids developing within nutritionally limited hosts exhibiting significantly shorter wings and legs. In contrast, food quality had comparatively little effect on virus-associated outcomes in the single-exposure treatments. While host-fate patterns differed across diets, we did not find significant evidence that food quality modified natural-enemy priority effects.

### 4.1. Asymmetric effects of arriving second

Arrival order of the natural enemies had a strong impact on the ultimate fate of the hosts, with both natural enemies performing worse when arriving second relative to their respective single enemy treatments. However, these reductions were asymmetric between the two natural enemies. When PiGV arrived first, parasitoid emergence declined relative to parasitoid-only exposure under both food-quality conditions, although parasitoids were still able to emerge from a substantial proportion of hosts following prior viral exposure. In contrast, when *V. canescens* arrived first, the probability of a PiGV-associated outcome decreased more substantially relative to the virus-only treatments. Across both nutritional environments, PiGV retained approximately 20% of its single-enemy success when arriving second, whereas the parasitoid retained approximately 50% (Table S3, Figure 2). These patterns resulted in significant asymmetric second-arrival effects in both high- and low-quality food treatments when compared to single-enemy treatment outcomes, although the degree of asymmetry did not vary significantly between food-quality treatments. PiGV suffered a greater proportional reduction in success on second arrival in either food-quality treatment than did the parasitoid. However, these observations do not imply that the two natural enemies directly interfere with one another.

To understand these asymmetries we need to distinguish between-host priority effects, where one natural enemy alters the environment that a subsequent natural enemy experiences, and developmental-stage mediated effects, where the host’s susceptibility varies across its developmental-mediated effects, in which host susceptibility changes as the host develops. Karvonen et al. (2019) and Hoverman et al. (2013) illustrate how timing can influence sequential infection outcomes. Here natural-enemy introductions were separated by several days to allow the first natural enemy some opportunity to colonize the host, but during this time the host continued to develop. Thus, host developmental stage at viral introduction was confounded with arrival order. Larvae in the virus-only and virus-first treatments were exposed to PiGV during their third instar, whereas larvae in the parasitoid-first treatment received PiGV at a later stage. This is important because susceptibility to granulovirus declines as *P. interpunctella* progresses through larval development. Mardan and Harein (1984) reported intermediate susceptibility to a granulosis virus in a third-instar larvae and relatively low susceptibility in a fourth- and fifth-instar larvae. Similarly, Laughton et al. (2017) selected third-instar larvae for PiGV resistance assays because later-instar larvae exhibited considerably greater viral resistance. It is likely that the reduced mortality associated with virus infection, following parasitoid-first exposure, results at least partly from the increased resistance of larvae exposed to virus as later instars, as well as from the presence of parasitoids in the host prior to virus exposure. We note that the dose of virus that we administered to larvae was approximately equivalent to the LD₅₀ for third-instar larvae, and may not elicit similar levels of mortality in later-instar larvae.

Because our virus-only treatment consisted exclusively of larvae exposed during their third instar, we lacked a later-instar virus-only treatment against which to assess the independent effects of developmental resistance. We can therefore not determine the relative contributions of prior parasitoid exposure, increased host developmental resistance, or interactions between them to the reduced PiGV-associated mortality following parasitoid-first exposure. Variation in the time interval between natural-enemy introductions could also affect the degree to which the first natural enemy introduced would modify the host and its environment, and therefore, the observed variation in host fate could be the result of the order and timing of natural-enemy introductions. A further limitation is that we measured host fate at the end of the experiment but did not measure viral establishment, viral replication, and parasitoid development within hosts. Therefore, the reduced incidence of virus-related effects in hosts that had been exposed to parasitoids, does not necessarily imply that hosts avoided viral infection, or cleared established infections. It may instead reflect increased developmental resistance, differences in viral replication, host mortality timing, parasitoid development, or the likelihood of competing final outcomes. Similarly, reduced parasitoid emergence from virus-first exposed hosts might be due to hosts being unsuccessfully parasitized or host death prior to the completion of parasitoid development. Contrary to our original expectation that prior parasitoid exposure would facilitate subsequent viral infection, we observed a substantial reduction in PiGV-associated mortality following parasitoid-first exposure. However, we cannot determine whether prior parasitoid exposure affected the initial establishment of the virus within the host.

Previous work in the same *P. interpunctella*-PiGV-*V. canescens* system provides further evidence for the ecological importance of arrival history. Begon et al. (1996) showed that adding a third species to this host-natural-enemy system altered the period of population cycles, whereas Sait et al. (2000) showed that the sequence in which the community was assembled influenced subsequent population dynamics, indicating that community composition and assembly history can have distinct ecological consequences. Comparable effects of exposure sequence have been observed in other host-parasite systems, though not always in the same direction. Sequential infections in *Daphnia magna* have produced asymmetric or unilateral priority effects (Manzi et al., 2021), and *Metschnikowia* parasites produced more spores when it arrived second rather than first (Clay et al. 2019). Priority effects can also have facilitative effects. Prior infection by one fungal pathogen strain increased susceptibility to subsequent infection by another strain in *Plantago lanceolata* (Halliday et al. 2020). Together, these studies demonstrate that priority effects do not universally favor earlier-arriving organisms but depend on how previous exposure modifies conditions for subsequent infections, and that asymmetric competition among natural enemies sharing a host is common, including in insects (Natsopoulou et al., 2015).

### 4.2. Reciprocal priority effects

Both natural enemies experienced greater success when introduced first rather than second under both nutritional conditions. Direct comparison of the two first-arrival advantages did not produce asymmetry under either high-quality or low-quality food, therefore neither natural enemies gained an advantage from arriving first. Direct comparison between natural enemies is constrained by experimental design. Sequential-exposure treatments exposed individual larvae to both natural enemies and each host contributed to a single final host-fate.PiGV-associated mortality and successful parasitoid emergence were not independent outcomes. Lethal PiGV infection precluded parasitoid emergence, and successful parasitoid emergence precluded a recorded PiGV-associated mortality. Because nearly all sequentially exposed hosts experienced one of these two enemy-associated fates, the two first-arrival odds ratios are similar, and comparing them provides limited information about the relative magnitude of interference between the natural enemies comparisons with their corresponding single-enemy treatments provide more informative tests of asymmetry. Thus, the order in which the natural enemies were introduced affected the success of both PiGV and *V. canescens*, although the low incidence of moth emergence following sequential exposure limited our ability to determine whether arrival order also affected moth emergence.

### 4.3. Asymmetric effects of subsequent natural-enemy exposure

Comparisons with single-enemy treatments also revealed asymmetric changes in the success of the first-arriving natural enemy following the subsequent introduction of the second natural enemy. Under high-quality food, PiGV-associated outcomes declined following subsequent parasitoid exposure whereas parasitoid emergence was almost unchanged following subsequent viral exposure. Similar findings were obtained for low-quality food, were PiGV-associated outcomes declined f while parasitoid emergence instead increased, The asymmetry was supported under high-quality food and under low-quality food (Table S4), with the relative disadvantage being greater for PiGV, although these differences do not independently demonstrate direct interference between natural enemies. Together with the asymmetric effects of arriving second, these observations suggest that *V. canescens* had a relative competitive advantage over PiGV under the conditions of our experiment.

When reared on low quality food, parasitoid-only treatment resulted in an emergence of 41.4%, about half that obtained on high quality food (82.1%). Following viral treatment, emergence increased to 76.7%, near the level obtained on high quality food. This possibly suggests that, in some cases, viral infection may facilitate development of parasitoids in nutritionally compromised hosts. In the present experiment however, this increase in emergence occurred from a low baseline level and we have no information regarding its source. Interestingly, the potential facilitative effect occurred in the opposite direction to that which we had originally anticipated, with greater parasitoid emergence following subsequent viral exposure rather than greater viral success following prior parasitoid exposure.

### 4.4. Effects of nutrition on the host and natural enemies

In the single-exposure experiments, effects of host food quality on host and parasitoid development and emergence outweighed effects associated with PiGV infection. Under low-quality food, adult moth emergence in untreated controls dropped to a much lower level, and likewise emergence of parasitoids in the parasitoid-only treatment fell considerably. Nutritional limitation therefore reduced the proportion of both moth and parasitoid offspring that completed development, while virus-associated outcomes remained comparatively stable across both food-quality conditions (Figure 3). Thus, variation in host food quality had differential effects on the success of the two natural enemies in the absence of competition between them.

These differences are consistent with previous work in the same host-virus system. Boots and Begon (1994) reduced the nutritional quality of *P. interpunctella* food using methylcellulose and found that poorer resources reduced host size, developmental rate, and fecundity without substantially altering granulovirus-associated mortality. Parasitoid development, by contrast, appears more dependent on host nutritional conditions. Harvey et al. (1995) found that the prolonged development and mortality of *V. canescens* increased when it developed in *P. interpunctella* hosts that were fed a poor diet. Because *V. canescens* develops inside its host, where it continues to feed and develop during the parasitoids development, it is more sensitive to host nutritional status during its development.

The effects of host nutritional quality also extended beyond emergence to the morphological characteristics of emerging offspring. Adult parasitoids developing within hosts maintained on low-quality food had significantly shorter wings and legs than those from hosts maintained on high-quality food (Appendix, Figure S1 and Table S7). Harvey and Thompson (1995) demonstrated a positive relationship between adult body size and egg complement in *V. canescens*, therefore these differences may have consequences for the reproductive output of the adult parasitoid, which we did not assess. We did not make comparable measurements of the adult moths, although shorter wing and leg lengths suggest that the restriction of nutrition to the host also limited the growth and development of the adult moths.

Hence, considering only the effect of natural-enemy associated host fate could lead to underestimation of the effect of reducing resources available to the host. Other mechanisms may lead to a modification of the host’s interaction with its parasites through the nutritional state of the host. Immune function is metabolically costly and so a host may need to allocate resources between growth and maintenance, and immune defences against infection (Eleftherianos et al., 2024). Tate and Schulz (2022) show that the outcome of an infection within a host will depend upon the interactions between the host’s energy resources, immune response and rate of parasite growth, rather than each process in isolation. Schulz et al. (2025) showed that gregarine infection modified the energy reserves and rate of development of its host in relation to the diet of the host but did not significantly affect the resistance of the host to subsequent bacterial infection, while coinfection altered immune-gene expression, gut damage, and host survival. Shikano and Cory (2015) also observed that the effect of variation in the environment on host performance was pathogen specific. Here, reducing the quality of food provided to hosts may have affected the resources available to *V. canescens* and the host physiological environment within which PiGV infected the host, but the comparatively unchanged probability of PiGV associated outcomes following single exposure suggests that nutritional stress did not affect the natural enemies equally. Triggs and Knell (2012a) likewise observed that the immunity of *P. interpunctella* was affected by combinatorial effects among environmental variables. Larvae in our experiment that experienced reduced quality food treatments were descended from adults that had developed on reduced quality food, so the nutritional environment experienced by larvae included that of their parents as well as their own. Triggs and Knell (2012b) show that food quality of parents affects the immune response of their offspring in *P. interpunctella*, with offspring fed poorer food quality showing reduced immune responses. Thus, our experiment may have included trans-generational effects on host development and/or the susceptibility of the host to its natural enemies, but since we did not vary the food quality experienced by parents and offspring independently we cannot distinguish their relative effects.

### 4.5. Food quality and sequential-exposure outcomes

Food quality was associated with different outcomes in sequential-exposure treatments rather than uniformly reducing the success of both natural enemies. When PiGV arrived first, the estimated probability of a virus-associated outcome increased under low-quality food compared with high-quality food, while parasitoid emergence declined. When *V. canescens* arrived first, parasitoid emergence remained comparatively high under both nutritional environments, while PiGV-associated outcomes remained consistently low (Figure 2). Parasitoid-first exposure under low-quality food resulted in substantially greater parasitoid emergence than the corresponding parasitoid-only treatment (Figure 2), despite nutritional limitation reducing parasitoid success in the single-enemy treatments. The effects of food quality cannot be explained simply by assuming that reduced resources decrease parasitoid development or increase host susceptibility to viral infection. None of the diet comparisons was statistically significant, neither the exposure-order × food-quality interaction for parasitoid success or PiGV-associated outcomes, nor the difference between diets in the asymmetry of subsequent natural-enemy exposure. Thus, we cannot conclude that the different diets changed the priority effect and its asymmetry. Although the success of the host and parasitoid was affected by food quality, we found no significant evidence that nutritional conditions modified the relative advantage of either natural enemy following sequential exposure. These patterns should also be interpreted in the context of the relationship between host nutrition, developmental rate, and developmental resistance. Natural-enemy introductions were delayed under low-quality food conditions to accommodate slower host development, but nutritional conditions may alter the relationship between chronological age, larval size, and developmental stage. Consequently, adjusting exposure timing between diets may not have fully standardized host physiological conditions at exposure. Without later-instar virus-only treatments under each food-quality condition, the contribution of host development, nutritional conditions, and prior parasitoid exposure cannot be resolved.

Similar context-dependent interactions have been demonstrated in other host-parasite systems. Fearon et al. (2025) similarly found that that diet differentially influenced infection and parasite development depending on parasite identity, affecting multiple stages of infection without producing equivalent changes in host immune responses. The closest insect comparison comes from Deschodt and Cory (2022), who exposed Trichoplusia ni larvae to a nucleopolyhedrovirus and*Beauveria bassiana* under dietary limitation. Although the two pathogens negatively affected one another, nutritional limitation did not uniformly change mortality outcomes but instead produced more specific effects on pathogen-associated traits. Sedlacek et al. (2025) found that host diet could alter priority effects between coinfecting parasites in Daphnia, providing a useful contrast to our nonsignificant exposure-order × food interaction. Poelman et al. (2014) providing a related insect example in which host resources and identity affected intrinsic competition between parasitoid larvae.Together with the results of Schulz et al. (2025), these studies suggest that nutritional conditions can modify some aspects of natural-enemy interactions while leaving others comparatively unchanged.

There are several processes in which these patterns could arise. One possibility is that the earlier-arriving natural enemy will deplete nutrients in the host needed by the second natural enemy. A second possibility is that the early-arriving natural enemy encountered by a host will stimulate, suppress, or redirect host immune defenses that will either inhibit or facilitate later-arriving natural enemies. Third, the susceptibility of a host to a natural enemy may change during the development of that host. Clearly, these processes need not be mutually exclusive, and a nutrient-poor environment could simultaneously constrain host immune investment and host development. Their consequences may differ depending on which natural enemy arrives and how long the early-arriving enemy has to modify the host environment. Within-host processes of this kind have consequences beyond the individual host. Rovenolt and Tate (2022) show that antagonistic and facilitative interactions among coinfecting parasites can alter infection outcomes and transmission, Clay et al. (2019, 2020) and Brian (2025) show that priority effects can influence pathogen coexistence and prevalence at the population level. Together with Sait et al. (2000), who showed that assembly sequence influenced population dynamics in this system, these studies provide a rationale for examining whether the differences in final host fate and offspring development observed here translate into population-level effects.

### 4.6. Future Directions

To distinguish the effect of arrival sequence from that of host developmental stage at time of exposure, future experiments should incorporate virus-only treatments in each larval instar along with appropriate single-enemy and sham-exposure controls of the same instar. Developmental resistance to PiGV could therefore be evaluated independently of any effect of prior parasitoid exposure. Manipulating the timing between exposure to PiGV and *V. canescens,* independently, would reveal if priority effects result from transient immune activation, resource depletion, and natural-enemy developmental effects. Taking direct measures of host immune activations (e.g., phenoloxidase, hemocytes, melanization, and host energetic reserves) and viral load and parasitoid establishment in hosts exposed to PiGV over time, would allow us to determine if the interactions are mediated via the host immune system, resource availability, or both. Furthermore, it would reveal whether reduced PiGV-associated mortality in some hosts is due to reduced establishment, replication, or clearance of PiGV. Expanding the range of resource-quality treatments, and crossing parental and offspring diets would identify nutritional thresholds from enemy effects, and differentiate diet effects from transgenerational effects. Finally, measuring the quantity and infectivity of PiGV occlusion bodies produced by hosts across exposure sequences, and the longevity and fecundity of resulting moth and parasitoid generations, would indicate if the effects of arrival-sequence and nutritional on final host fate will have implications for the population dynamics of natural enemies.

### 4.7. Conclusion

Our findings demonstrate that the outcomes of interactions between PiGV and *V. canescens* cannot be predicted solely from the independent effects of either natural enemy. Final host fate depended on natural-enemy exposure history, with both natural enemies experiencing greater success when introduced first rather than second. Comparisons with single-enemy treatments demonstrated significant asymmetric changes in natural-enemy success following sequential exposure, with the greater relative disadvantage falling on PiGV. Food quality shaped the successful development of moth and parasitoid offspring, reducing adult emergence and significantly decreasing the wing and leg lengths of emerging parasitoids, but we found no evidence that it modified priority effects. Because host developmental stage at viral exposure varied with arrival order, the contributions of developmental resistance to these patterns remains an open question. More generally, predicting the consequences of exposure to multiple-natural-enemies requires considering not only the identities of interacting organisms, but the order in which they arrive, the developmental condition of their shared host, and the environment in which the interactions occur.

## CRediT authorship contribution statement

### Lily Buenting

Conceptualization, Methodology, Validation, Investigation, Writing - Original Draft, Writing - Review & Editing, Project administration, Funding acquisition.

### Susana Cadavid-Palacio

Data curation, Formal analysis, Investigation, Methodology, Supervision, Validation, Visualization, Software, Project administration.

### Senay Yitbarek

Writing – review & editing, Supervision, Resources, Project administration, Funding acquisition, Conceptualization.

## Acknowledgements

LB would like to acknowledge support from the Summer Undergraduate Research Fellowship (SURF) at the University of North Carolina at Chapel Hill.

