## Supplementary Material for "Infection sequence, but not host diet, determines the outcome of natural-enemy interactions between a granulovirus and a parasitoid in *Plodia interpunctella*"

### Developmental time of *Plodia interpuntella* and *Venturia canescens* under different resources

We measure the developmental time in days that takes Plodia to emerge as a moth adult on the control treatments, same for the parasitoid emergence. These were measured under high and low food quality treatments.

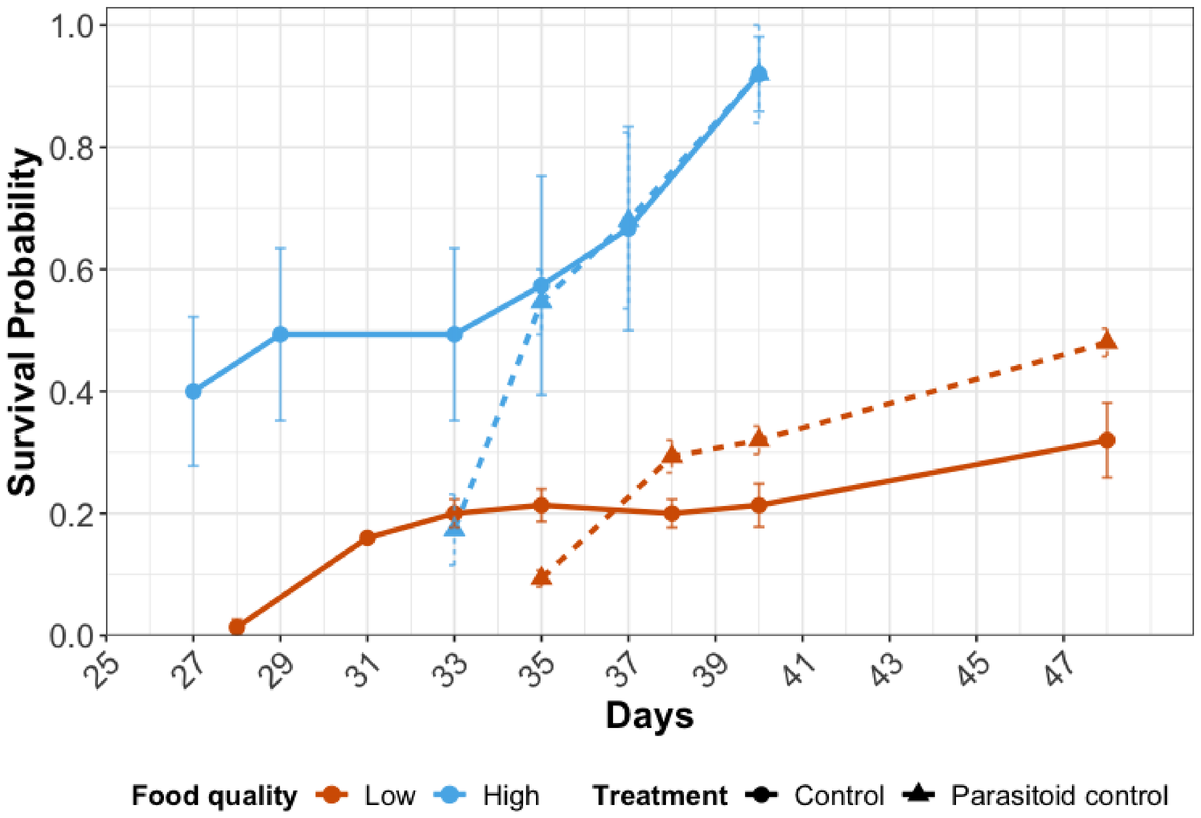


**Figure S1.** Survival probability of *Plodia interpunctella* on Control treatment (without any enemy), under high and low quality food (color). And survival probability of *Venturia canescens* on control treatment (See Shape) under both quality food treatments.

### Morphological measurements for Parasitoids

We check whether host nutritional conditions influenced the morphological characteristics of emerging parasitoid offspring, adult *V. canescens* collected from the controls experimental treatments were measured following emergence. Wing and leg lengths were measured using the software imageJ version1.54G, then we evaluate differences in parasitoid morphology between individuals developing within hosts maintained on high-quality and low-quality food. These measurements were used to assess whether the effects of host food quality extended beyond successful parasitoid emergence to the physical characteristics of emerging offspring.

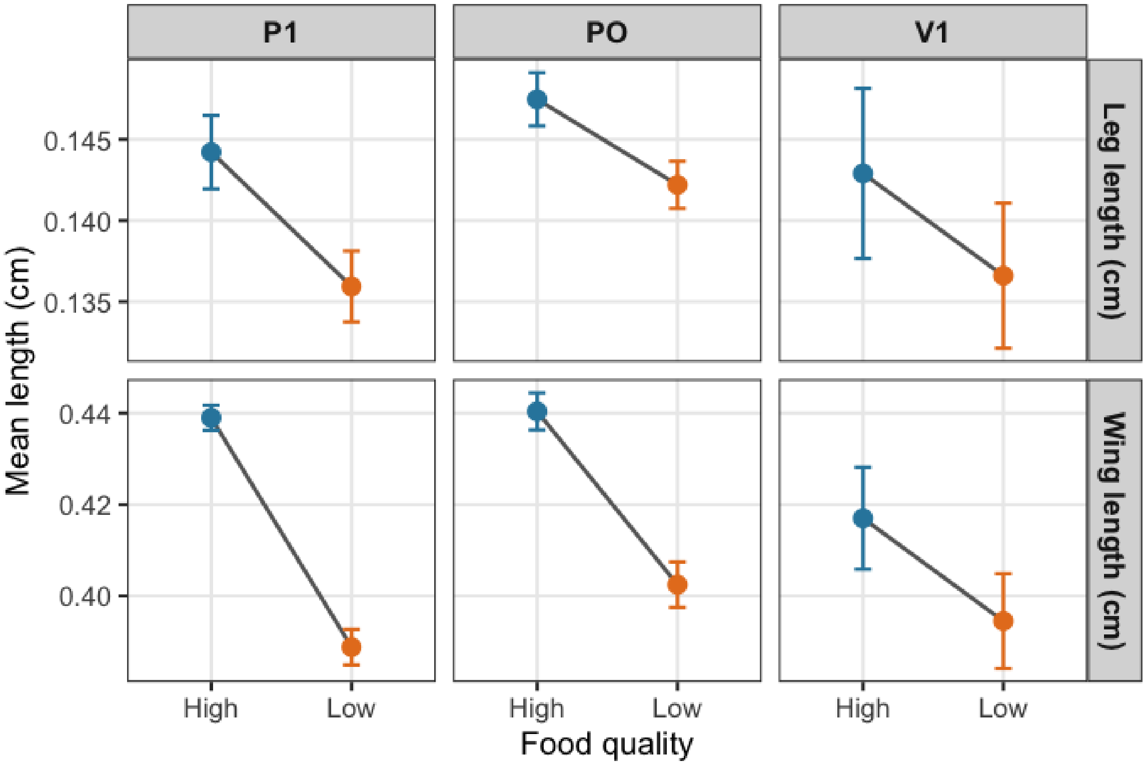


**Figure S2.** Wing and leg measurements under two food resource conditions across three treatments. The treatments PO represent the parasitoid control, P1 was the parasitoids added first, and V1 was the treatments in which the virus was added first.

### Statistical analysis Supplementary tables

| Response | Food | First<br>(% Outcome) | Second<br>(% Outcome) | OR (95% CI) | p-value |
| --- | --- | --- | --- | --- | --- |
| PiGV infection | High | 49.3 | 16.3 | 4.99 (2.08-11.95) | 0.0017 |
| Parasitoid success | High | 82.6 | 43.3 | 6.20 (2.83-13.58) | <0.001 |
| PiGV infection | Low | 72.1 | 16.4 | 13.11 (5.05-34.00) | <0.001 |
| Parasitoid success | Low | 76.7 | 20.6 | 12.71 (5.43-29.73) | <0.001 |

**Table S1.** Reciprocal first-arrival advantages.Comparisons of PiGV infection and *Venturia canescens success between reciprocal sequential-exposure treatments within each food-quality condition. Odds ratios (OR) and 95% confidence intervals (CI) were estimated using quasi-binomial generalized linear models (GLMs) with a logit link, treating experimental boxes as independent replicates. Unadjusted planned contrasts compared the odds of natural-enemy success when arriving first versus second. ORs greater than 1 indicate a first-arrival advantage, whereas OR below 1 indicate a second-arrival advantage. Statistical significance was assessed against the null hypothesis of OR = 1, with $\alpha = 0.05$. Percentages represent the observed proportion of successful outcomes among recorded larval outcomes for each natural enemy and exposure order.

| Food quality | ROR | 95% CI | p-value |
| --- | --- | --- | --- |
| High | 0.805 | 0.625-1.037 | 0.093 |
| Low | 1.032 | 0.741-1.438 | 0.853 |
| Low / High | 1.282 | 0.845-1.946 | 0.243 |

**Table S2.** GLM-based comparison of first-arrival advantages between natural enemies. Asymmetry in first-arrival advantages was quantified as the ratio of odds ratios (ROR), calculated by dividing the first-versus-second arrival OR for PiGV by the corresponding OR for *V. canescens* within each food-quality environment. ROR values below 1 indicate a greater first-arrival advantage for the parasitoid, whereas values above 1 indicate a greater advantage for PiGV. Confidence intervals and p-values evaluate the null hypothesis of ROR = 1. The last row compares RORs between low- and high-quality food to determine whether food quality modifies the magnitude of asymmetry.

| Enemy | Food | Exposure | Mean success (%) | RR | lnRR | 95% CI (lnRR) | Corrected lnRR |
| --- | --- | --- | --- | --- | --- | --- | --- |
| PiGV | High | Alone | 81.1 | Reference | — | — | — |
| PiGV | High | First | 49.2 | 0.607 | −0.500 | −0.602 to −0.398 | −0.501 |
| PiGV | High | Second | 15.9 | 0.196 | −1.629 | −2.393 to −0.865 | −1.555 |
| Parasitoid | High | Alone | 81.8 | Reference | — | — | — |
| Parasitoid | High | First | 82.9 | 1.013 | 0.013 | −0.161 to 0.187 | 0.016 |
| Parasitoid | High | Second | 42.9 | 0.524 | −0.645 | −0.841 to −0.449 | −0.642 |
| PiGV | Low | Alone | 84.9 | Reference | — | — | — |
| PiGV | Low | First | 71.9 | 0.847 | −0.166 | −0.318 to −0.013 | −0.167 |
| PiGV | Low | Second | 17.4 | 0.205 | −1.585 | −2.238 to −0.931 | −1.534 |
| Parasitoid | Low | Alone | 41.6 | Reference | — | — | — |
| Parasitoid | Low | First | 75.8 | 1.822 | 0.600 | 0.409 to 0.791 | 0.599 |

| | | | | | | | |
|---|---|---|---|---|---|---|---|
| Parasitoid | Low | Second | 21.1 | 0.508 | −0.677 | −1.076 to −0.278 | −0.662 |

**Table S3.** Relative natural-enemy success across exposure treatments and food-quality environments. Response ratios (RR) were calculated by dividing the mean box-level proportion of successful outcomes when each natural enemy arrived first or second by its corresponding mean success in the single-enemy treatment. Response ratios were natural-log transformed (lnRR), and 95% confidence intervals (CI) were calculated using the delta-method sampling variance and a normal approximation. Bias-corrected log response ratios were calculated following Lajeunesse (2015). RR values below 1 (negative lnRR) indicate reduced success relative to single-enemy exposure, whereas values above 1 (positive lnRR) indicate increased success. Confidence intervals overlapping zero indicate insufficient evidence of a difference relative to single-enemy exposure.

| Food quality | PiGV first/alone OR (95% CI) | p-value | Parasitoid first/alone OR (95% CI) | p-value | ROR (95% CI) | p-value |
|---|---|---|---|---|---|---|
| High | 0.226 (0.109-0.467) | <0.001 | 1.029 (0.461-2.295) | 0.941 | 0.220 (0.075-0.648) | 0.009 |
| Low | 0.496 (0.207-1.189) | 0.108 | 4.667 (2.313-9.417) | <0.001 | 0.106 (0.035-0.326) | <0.001 |
| Low vs. High | — | — | — | — | 0.484 (0.102-2.296) | 0.338 |

**Table S4.** Asymmetric effects of subsequent natural-enemy exposure across food-quality environments. Odds ratios (ORs) and their 95% confidence intervals (CIs) were estimated from a quasi-binomial GLM with an Enemy × Co-exposure × Food quality interaction. Individual ORs compare natural-enemy success when arriving first relative to single-enemy exposure. Asymmetry was quantified as the ratio of odds ratios (ROR = ORpigv/ORparasitoid), with 95% CIs obtained by back-transforming contrasts and their confidence limits from the log-odds scale. ROR values below 1 indicate a more negative relative effect of subsequent exposure on PiGV than on the parasitoid. The last row compares RORs between food environments to assess whether food quality modifies the magnitude of asymmetry. All p-values and CIs are unadjusted.

| Food quality | PiGV second/alone OR (95% CI) | p-value | Parasitoid second/ alone OR (95% CI) | p-value | ROR (95% CI) | p-value |
| --- | --- | --- | --- | --- | --- | --- |
| High | 0.045 (0.019-0.107) | <0.001 | 0.166 (0.073-0.375) | <0.001 | 0.273 (0.083-0.893) | 0.034 |
| Low | 0.038 (0.014-0.104) | <0.001 | 0.367 (0.165-0.819) | 0.018 | 0.103 (0.028-0.375) | 0.002 |
| Low vs. High | — | — | — | — | 0.377 (0.065-2.179) | 0.256 |

**Table S5.** Asymmetric effects of arriving second across food-quality environments. Odds ratios (ORs) and their 95% confidence intervals (CIs) were estimated from a quasi-binomial GLM with an Enemy × Exposure × Food quality interaction. Individual ORs compare natural-enemy success when arriving second relative to single-enemy exposure. Asymmetry was quantified as the ratio of odds ratios (ROR = OR PiGV / OR parasitoid), with 95% CIs obtained by back-transforming model contrasts and their confidence limits from the log-odds scale. ROR values below 1 indicate a greater relative disadvantage for PiGV when arriving second than for the parasitoid. The last row compares RORs between food environments to assess whether food quality modifies the magnitude of asymmetry. All confidence intervals and p-values are unadjusted.

A. Single-exposure comparisons

| Response | High (%) | Low (%) | OR (95% CI) | p-value |
| --- | --- | --- | --- | --- |
| Adult moth emergence, control | 81.2 | 27.9 | 11.14 (4.30-28.86) | 0.002 |
| Parasitoid success, parasitoid only | 82.1 | 41.9 | 6.39 (3.46-11.79) | 0.001 |
| PiGV infection, virus only | 81.1 | 83.9 | 0.83 (0.22-3.17) | 0.713 |

B. Quasi-binomial interaction tests

| Response | Interaction | F statistic | p-value |
| --- | --- | --- | --- |
| Parasitoid success | Treatment × Food | $F(2,12) = 4.42$ | 0.037 |
| PiGV infection | Treatment × Food | $F(2,12) = 1.59$ | 0.248 |
| Parasitoid success | Arrival order × Food | $F(1,8) = 1.45$ | 0.264 |
| PiGV infection | Arrival order × Food | $F(1,8) = 2.82$ | 0.133 |

**Table S6.** Food-quality effects and treatment interactions. (A) Effects of host food quality on adult moth emergence, PiGV infection, and *Venturia canescens* success in control and single-enemy treatments. Percentages represent model-estimated probabilities based on recorded host outcomes. Odds ratios (ORs) compare high- relative to low-quality food, with ORs greater than 1 indicating higher odds of success under high-quality food. Confidence intervals (95% CIs) were obtained on the log-odds scale using model-based standard errors and the t-distribution with four residual degrees of freedom, and subsequently back-transformed. (B) Quasi-binomial generalized linear model (GLM) interaction tests assessing whether treatment effects or first-arrival advantages differed between food-quality conditions.

Experimental boxes were treated as independent replicates. Statistical significance was assessed using t-tests for individual contrasts and F-tests for interaction terms. All p-values are unadjusted ($\alpha = 0.05$).
